# Quantitative particle agglutination immunoassay using microimaging and artificial intelligence-assisted image analysis for point-of-care biomarker testing

**DOI:** 10.64898/2026.12.21.775695

**Authors:** Atsuhiro Yamaguchi, Kohei Toda, Shinji Takeoka, Nobuharu Hiruma, Keitaro Sou

## Abstract

Particle agglutination is a simple immunoassay for sensing biomarker molecules, including infectious disease pathogens, proteins, and antibodies. However, the development of portable sensing technologies for point-of-care testing (POCT) that can quantitatively detecting latex agglutination with high sensitivity remains a challenge. In this study, we present an image-based latex agglutination assay that utilizes a microimaging technology and artificial intelligence (AI) to enable rapid and quantitative testing of biomarkers. An experimental prototype of a portable microscopic device equipped with a semiconductor imaging sensor was developed to capture micro-resolution images of latex agglutinates. Using qualitative latex agglutination reagents and C-reactive protein (CRP) as an inflammatory biomarker, image analysis revealed progressive broadening of the grayscale intensity histogram during latex agglutination. We extracted the standard deviation of this histogram as a feature that represents the degree of latex agglutination. Detailed quantitative analysis using a quantitative latex agglutination reagent demonstrated that the change in histogram standard deviation following CRP addition correlated with CRP concentration, as described by a five-parameter logistic model. Furthermore, an AI-assisted analytical model that processes CRP concentration and image-derived intensity features using supervised machine learning achieved high predictive performance, with an R^2^ value of 0.992. Predicted CRP concentrations in plasma samples using the machine learning model showed a good correlation with those obtained using the conventional turbidimetric method based on absorbance measurement. This approach, integrating portable microimaging with AI-assisted image analysis, offers a simple and rapid strategy for quantitative POCT using latex agglutination assays.

## 1. Introduction

Point-of-care testing (POCT) has grown significantly in recent years as a means of addressing the global expansion of home healthcare and infectious disease outbreaks, due to its ability to be performed immediately, rapidly, and conveniently in locations lacking advanced equipment or personnel with specialized expertise.^1–3^ As for biomarker testing, POCT has the advantage to reduce testing time and lessen the burden on patients by eliminating the need for specimen transport to a clinical laboratory.^4, 5^

Immunoassays using antigen-antibody reactions are the primary principle for detecting biomarkers relating with inflammatory diseases and infection. Several assay formats have been developed to detect antigen-antibody reactions. Lateral flow immunochromatographic assays are widely used for testing biomarkers, as these tests are rapid, low-cost, simple, and don’t require dedicated analyzers, leading to their widespread commercialization. However, immunochromatography only yields qualitative or semi-quantitative results, making it unsuitable for situations requiring quantitative testing.^6–8^ In addition, the sensitivity of immunochromatography is relatively low compared to other types of immunoassay, causing false negatives. On the other hand, enzyme-linked immunosorbent assay (ELISA), in which the biomarker signal is amplified by an enzymatic reaction, is a method that improves the sensitivity and quantitative limitations of immunochromatography. However, ELISA is generally performed in a laboratory and is not adaptable for point-of-care settings because ELISA requires multiple steps for dispensing, incubation, washing, and enzymatic reaction, which demand a high level of technical skill and take for several hours in total.^9, 10^

Using antibody– or antigen-coated nano– or microparticles is a promising approach that allows for rapid signal amplification in immunoassays.^11–13^ A latex agglutination method that detects biomarkers by monitoring the agglutination of antibody-coated latex beads mediated by antigen-antibody interactions is a simple and rapid technique in immunoassays using particles.^14,15^ The significant advantage of the latex agglutination method is that the measurement can be performed after simply mixing serum, plasma, or urine samples with antibody-coated latex reagents without any separation and washing processes. In addition, the occurrence of latex bead agglutination can be recognized as a clumping of beads by an observation with the naked eye without a specific detector and analyzer. Although these features of the latex agglutination method make it advantageous for POCT, the visual assessment has limitations due to low sensitivity, operator-dependent variation, and being semi-quantitative at best.^15,16^ Clinical biomarker tests often need to be quantitative, because the level of biomarkers in samples is an important indicator for diagnosing disease and its severity, and monitoring the effectiveness of treatment. Therefore, the immunoturbidimetric or immunonephelometric assay, which measures changes in absorbance or scattered light intensity due to the agglutination of latex beads, is commonly used for quantification of the latex agglutination test in clinical testing. However, turbidimetry and nephelometry analyzers used as a medical device are usually stationary precision instruments, which pose challenges for portability, limiting their applicability in POC settings.^17^ While compact turbidimeters have been developed for applications such as water quality testing and bacterial growth monitoring, they generally require a sample volume of several milliliters. Consequently, there is a demand for the development of latex agglutination methods that can test microliter-scale samples and facilitate quantitative POCT applications.

Advances in image processing techniques in artificial intelligence (AI) have led to attempts to utilize image-based healthcare monitoring and diagnostics prediction in POCT.^18,19^ Previous studies have reported the quantification of the latex agglutination method by image analysis using parameters such as the total change in intensity within the image region divided by the total number of pixels,^20^ or the proportion of agglutinated particles among all particles.^21^ Furthermore, recent studies reported that AI-assisted image-based analysis is effective for the quantification of biomarkers using the latex agglutination method.^22,23^ However, since smartphones, optical microscopes, or holographic microscopes are used for image acquisition, challenges remain regarding either image quality and detection sensitivity or portability from the perspective of POCT application. Furthermore, extracting features from images that quantitatively represent the agglutination of latex particles is a key factor in achieving explainable and high prediction accuracy in AI-assisted analysis.

In this study, we assembled an experimental prototype microscopic device incorporating a semiconductor imaging sensor to overcome limitations imposed by device portability. By using the captured image data of latex agglutinate dispersions filled in a micro chamber chip (0.1-mm-thick, 10 µL), an image analysis method for quantifying biomarkers was investigated. In image processing and analysis, we compared three analytical models: (Model 0) a curve fitting method using the correlation between feature values extracted from images by the Image J-based algorithm and biomarker concentration, (Model 1) a fully AI-assisted deep learning in which the image data is input into a neural network model for AI prediction, (Model 2) an AI-assisted machine learning in which the dataset of feature values extracted from images by the Image J-based algorithm are input into a neural network model for AI prediction (**Figure 1**). The precision and accuracy of these three analytical approaches in biomarker quantification were compared to validating the use of AI for image analysis.

**Figure 1.**
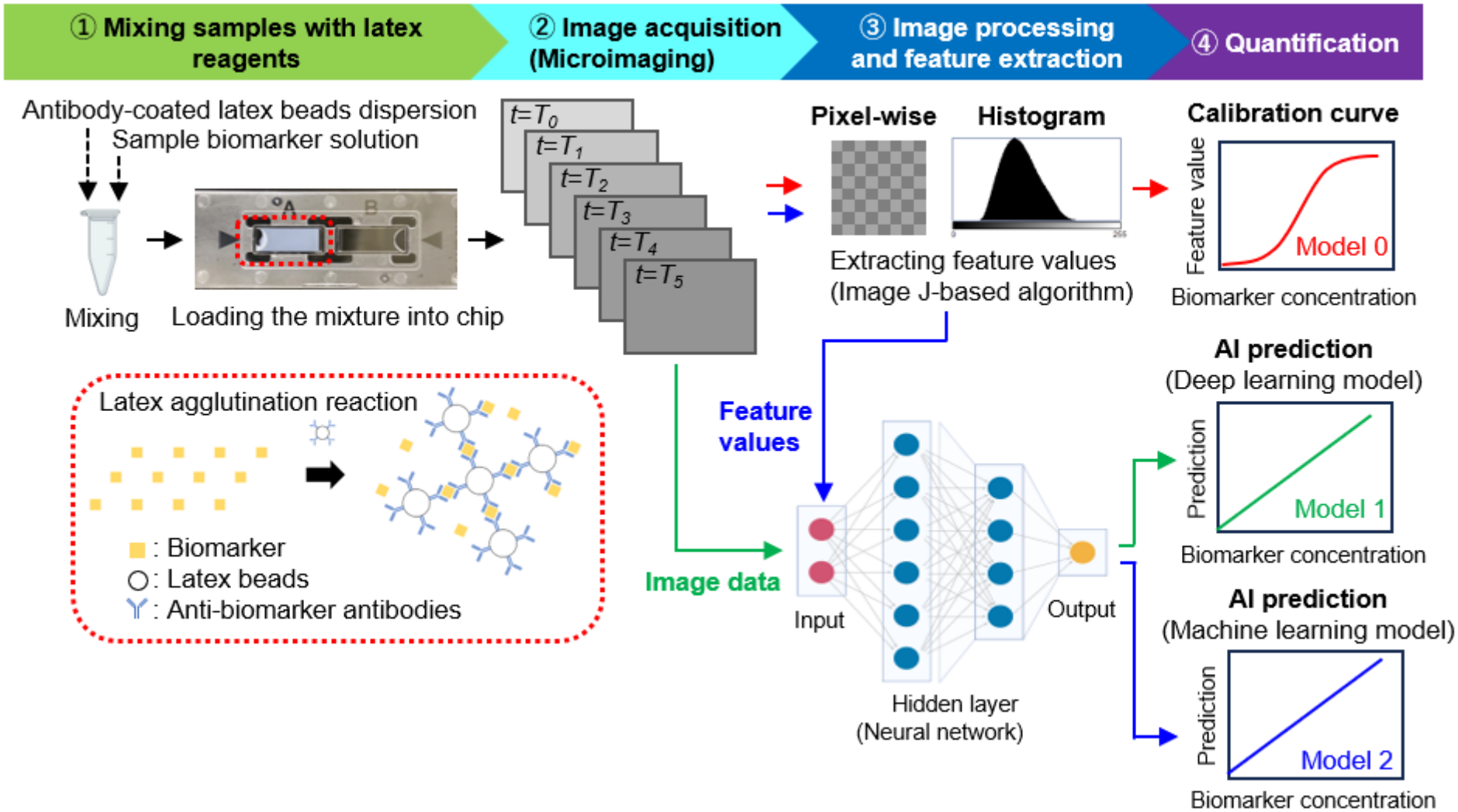
The schematic diagram of the microimaging-based particle agglutination assay. The mixture of latex reagent and biomarker solution was loaded into a chip, and then images were acquired using the portable observation system shown in **Figure S1**. Three image analysis approaches: a conventional approach based on a correlation between feature values extracted from images and biomarker concentration (Model 0, red arrow route), a fully AI-assisted approach in which the image data is input into a deep learning for AI prediction (Model 1, green arrow route), a partially AI-assisted approach in which the feature values extracted from images are input into a machine learning for AI prediction (Model 2, blue arrow route), were considered for quantification of biomarkers.

## 2. Experimental

### 2.1 Materials

Qualitative CRP Test A kit was obtained from Sanwa Kagaku Kenkyusho Co., Ltd. (Nagoya, Japan). IFCC Serum CRP International Standard (4.12 mg/dL) was purchased from the Reference Material Institute for Clinical Chemistry Standards (Kanagawa, Japan). Dulbecco’s Phosphate Buffered Saline (Ca, Mg free) (D-PBS) was purchased from Fujifilm Wako Pure Chemical Corporation (Osaka, Japan). The disposable hemocytometer DHC-N01 (C-Chip) was purchased from NanoEntek, Inc. (Seoul, Korea). Quantitative Nanopia® CRP and CRP calibrator A for Nanopia® CRP were purchased from Sekisui Medical Co., Ltd. (Tokyo, Japan).

### 2.2 Assembly of the microscopic device incorporating an imaging unit

An imaging unit (AminoME, IDDK Co., Ltd., Tokyo, Japan) (**Figure S1 (A)**) equipped with a 13.1-megapixel (4208 × 3120 pixels) CMOS image sensor (4.7 × 3.4 mm) was customized by attaching a 2× objective lens (Product code: 36-278, Edmund Optics Inc., Barrington, NJ, USA). The USB extension cable was purchased from Shenzhen LvLian Technology Co., Ltd. (Shenzhen, China). Stages (Model Numbers: B08-17, B08-11-1, A47-2) were purchased from Suruga Seiki Co., Ltd. (Shizuoka, Japan). An aluminum plate (1.5 mm × 200 mm × 3 mm) and a stainless-steel plate (1.0 mm × 100 mm × 200 mm) were purchased from Taiho Trading Co., Ltd. (Tokyo, Japan). A dome-shaped white LED (5050 3chipSMD) was purchased from Akiba LED Pikari-kan (Tokyo, Japan). The microscopic device was prototyped by assembling the AminoME imaging unit and these parts. The imaging unit was fixed to an aluminum plate after being joined with a USB extension cable and an objective lens. The stage was bonded to the aluminum plate adjacent to the imaging unit after attaching a pre-cut stainless-steel plate. The white LED light was positioned directly above the CMOS sensor of the imaging unit to capture an image from transmitted light (**Figures S1 (B), (C)**).

### 2.3 Image acquisition of the latex agglutination

Time-dependent changes in the latex agglutination reaction using CRP solutions of various concentrations were monitored using the microscopic device. Six CRP solution concentrations (0, 0.1, 0.4, 0.7, 1.0, and 4.0 mg/dL) were prepared by mixing the IFCC serum CRP international standard with D-PBS. The mixing amounts of each solution are summarized in **Table S1**. To 12.5 µL of the buffer solution included with the CRP Test A kit, 1 µL of each CRP solution concentration (0, 0.1, 0.4, 1.0, and 4 mg/dL) was added and mixed. Additionally, samples were prepared to simulate the use of 8 mg/dL or 16 mg/dL CRP solutions by mixing 11.5 µL of buffer with 2 µL of 4 mg/dL CRP solution or 9.5 µL of buffer with 4 µL of 4 mg/dL CRP solution, respectively. With the C-Chip, which is a disposable cell counting chip with a 100 µm thick flat chamber, positioned on the stainless-steel plate of the observation system, 12.5 µL of the anti-CRP antibody-coated latex reagent included with the CRP Test A kit was added to the mixture of buffer and CRP solution. After confirming the latex reagent had been thoroughly mixed by pipetting, the solution was immediately injected onto the C-Chip. The microscopic device was covered with a dark curtain to block out ambient light, and the timer was started. The entire process, from mixing the latex reagent to injection and starting the timer, was completed within 10 s. The timing when the timer was started immediately after mixing was set as 0 min, and images were captured every minute for 10 min using the microscopic device.

Using quantitative Nanopia® CRP, the time-dependent changes in the latex agglutination reaction for each CRP concentration were observed by the microscopic device. Using a micropipette, 1 µL of CRP calibrator solution for Nanopia® CRP at various concentration was mixed with 6 µL of buffer solution included in the Nanopia® CRP. The mixture was then mixed 20 µL of the anti-CRP antibody-coated latex reagent included in the Nanopia® CRP by pipetting. After confirming thorough mixing of the latex reagent, the mixture was immediately filled into the C-Chip positioned on the stainless-steel plate of the observation system. A dark cover was placed over the observation system, the microscopic device was focused on the latex beads, and the timer was started. The start time was standardized to 35 s after mixing the latex reagent. The latex agglutination reaction was allowed to proceed for 5 minutes under static conditions within C-Chip, and images were captured using the microscopic device every minute from the start time.

### 2.4 Image processing and analysis

We attempted a quantitative analysis of the latex agglutination reaction by converting the time-dependent changes in agglutination state captured via the microscopic device into intensity histograms. The captured images were imported into image processing software (ImageJ version 1.54h, National Institutes of Health, USA). A 256-level intensity histogram was created for all pixels composing the digital image. To quantify the change in shape of the intensity histogram due to the progression of the agglutination reaction, the standard deviation of the intensity values in each histogram was calculated using the image processing software. The amount of change from the start of agglutination was calculated every minute. In experiments using the CRP Test A kit, the change in standard deviation at 3, 5, and 10 min after agglutination onset was plotted against CRP concentration. In experiments using Nanopia® CRP, the change in standard deviation at 5 min after the start of agglutination was plotted against CRP concentration, and a calibration curve was created using a 5PL curve fit (Model 0).

To perform AI-assisted image analysis, the captured full-field images (4208×3120 pixels) were segmented into 234 images (224×224 pixels). These segmented images were introduced into two types of regression analyses: one based on deep learning using image datasets (Model 1), and the other based on machine learning using intensity standard deviation datasets (Model 2) (**Figure S2**).

For the deep learning model (Model 1), the segmented images captured every minute over 5 min after mixing CRP were used as input data. Pixel values were normalized to a range of 0 to 1. The difference between each image taken 1 to 5 minutes and the baseline image taken at 0 minutes was calculated on a pixel-by-pixel basis.^24^ The resulting five difference images were used as input to the convolutional neural network (CNN). During training, the same vertical and horizontal flips were applied to all time points. CNNs are used to analyze local patterns in agglutination images.^23^ In this study, a CNN regression model was developed using TensorFlow/Keras to capture local changes caused by agglutination in difference images. The model consisted of a 16-filter convolutional layer and depth-separated convolutional layers^25^ with 32, 64, and 96 filters; batch normalization, ReLU, and max-pooling were applied to each layer. This was followed by global average pooling, a fully connected layer with 64 units, dropout, and a linear output layer. The Adam optimizer and Huber loss function were employed, and the model was trained with a batch size of 16.^26,27^ For model evaluation, three-fold cross-validation, designating one of three independent experiments as the validation set and the remaining two as the training sets were used. Using the median optimal number of epochs obtained from the cross-validation, the final model from the entire dataset (n1–n3) was build. The concentrations of samples not included in the training set were predicted as independent test data, and the performance was evaluated using the coefficient of determination (R²).

For the machine learning model (Model 2), each segmented image was processed using ImageJ to calculate the feature value of intensity standard deviation (STDEV) from the intensity histogram. To construct the training dataset, the change in STDEVs at 1, 2, 3, 4 and 5 min were calculated as an input feature linked with sample concentration as a target variable. A multilayer perceptron regression model based on TensorFlow/Keras was used to predict concentrations.^22^ The model consisted of an input layer, fully connected layers with 16 and 8 units, respectively, and a linear output layer with 1 unit. The hidden layers used the ReLU activation function, L2 regularization, and Dropout. The input values were normalized using the mean and standard deviation calculated from the training data, and the model was trained using the Adam optimizer and the Huber loss function.^26,27^ The three-fold cross-validation, determination of the optimal number of epochs, building the final model, and evaluation of the independent test data for machine learning were performed using the same methods as in the deep learning described above. For the Model 1 and Model 2, a NVIDIA GeForce RTX 4070 12GB GPU, an Intel® Core™ i9-14900 CPU, and 64GB RAM were used to train the network.

### 2.5. Correlation analysis with the conventional turbidimetry

As the conventional turbidimetry using the Nanopia® CRP, CRP concentrations were quantified by measuring absorbance using a UV-visible spectrophotometer (V-660, Nippon Spectra Co., Ltd.) according to the example protocol described in the kit instruction.^28^ First, 480 µL of buffer was added to 9.8 µL of CRP standard sample, and the mixture was incubated at 37°C for 5 minutes. Next, 480 µL of latex reagent was added, and the mixture was transferred to a BRAND^®^ semi-micro cuvette with a 10 mm optical pass length (BR759115, BRAND GMBH + CO KG, Wertheim, Germany). Absorbance measurements began 35 seconds after the addition of the latex reagent. Absorbance was measured at two wavelengths, 570 nm and 800 nm, at the start of the measurement (0 minutes) and 4 minutes and 25 seconds later. The difference in absorbance between the two wavelengths at each measurement point was calculated, and the difference between the values at the start of the measurement and 4 minutes and 25 seconds later was also determined. The relationship between the change in absorbance obtained for each sample and the CRP concentration was approximated using offset power model, and a calibration curve was constructed.

Next, the measurements were performed on samples containing human plasma in the same protocol. The studies involving human subjects were approved by the Ethics Review Committee on Research with Human Subjects of Waseda University (approval no. 2023-376) and conducted in accordance with the Declaration of Helsinki. Peripheral blood was collected in capillary tube for blood sampling (MBS capillary, EDTA-2K, Ariake Medical Laboratory, Inc., Tokyo, Japan) via fingerstick from three donors. The blood samples were centrifuged (1000 g, 10 minutes) to collect plasma as a supernatant. To prepare test samples with various CRP concentrations, 4.9 µL of human plasma was mixed with 4.9 µL of CRP solution prepared to have concentrations of 0.3, 0.6, 1.0, 1.4, 2, 4, 6, 10, 14, and 20 mg/dL, yielding a total of 30 samples. The absorbance was measured for each sample, and the CRP concentration was calculated using a calibration curve based on the resulting change in absorbance. For the same 30 samples, CRP concentration was predicted using image processing and analysis using the AI-assisted models described in Section 2.4 above. A Passing–Bablok regression analysis which is a nonparametric regression method that evaluates proportional and constant errors between measurement methods, was performed to analyze the correlation between the CRP concentrations determined by the conventional turbidimetry based on absorbance measurements and present image-based method.

## 3. Results and discussion

### 3.1 Microimaging and feature extraction for quantification of the latex agglutination test

Qualitative and quantitative kits for CRP, which is a representative inflammatory biomarker, are commercially available as latex agglutination reagents. First, we evaluated a microimaging-based assay using a qualitative test kit (CRP Test A kit). Latex reagent and various concentrations of the CRP sample solution were mixed in the ratios described in **Table S1**. The mixture was then immediately introduced into C-Chip and images were captured over time by using the portable microscopic device shown in **Figure S1**.

**Figure 2 (A)** shows the full images captured during a ten-minute observation period. As the images were formed by light passing through the latex dispersion, areas with less transmitted light due to scattering by latex particles appear darker. Initially, the latex particles are uniformly dispersed, resulting in a uniform gray appearance across the entire image area. No visible changes in the images were observed up to 10 min after the addition of CRP at concentrations below 0.7 mg/dL. Texture changes in the images were observed after the addition of CRP at 1.0 mg/dL and above, indicating the clustering of latex particles. Changes in texture are more clearly observed in magnified images of the region of interest at 1.0 and 4.0 mg/dL (**Figure 2 (B)**).

**Figure 2.**
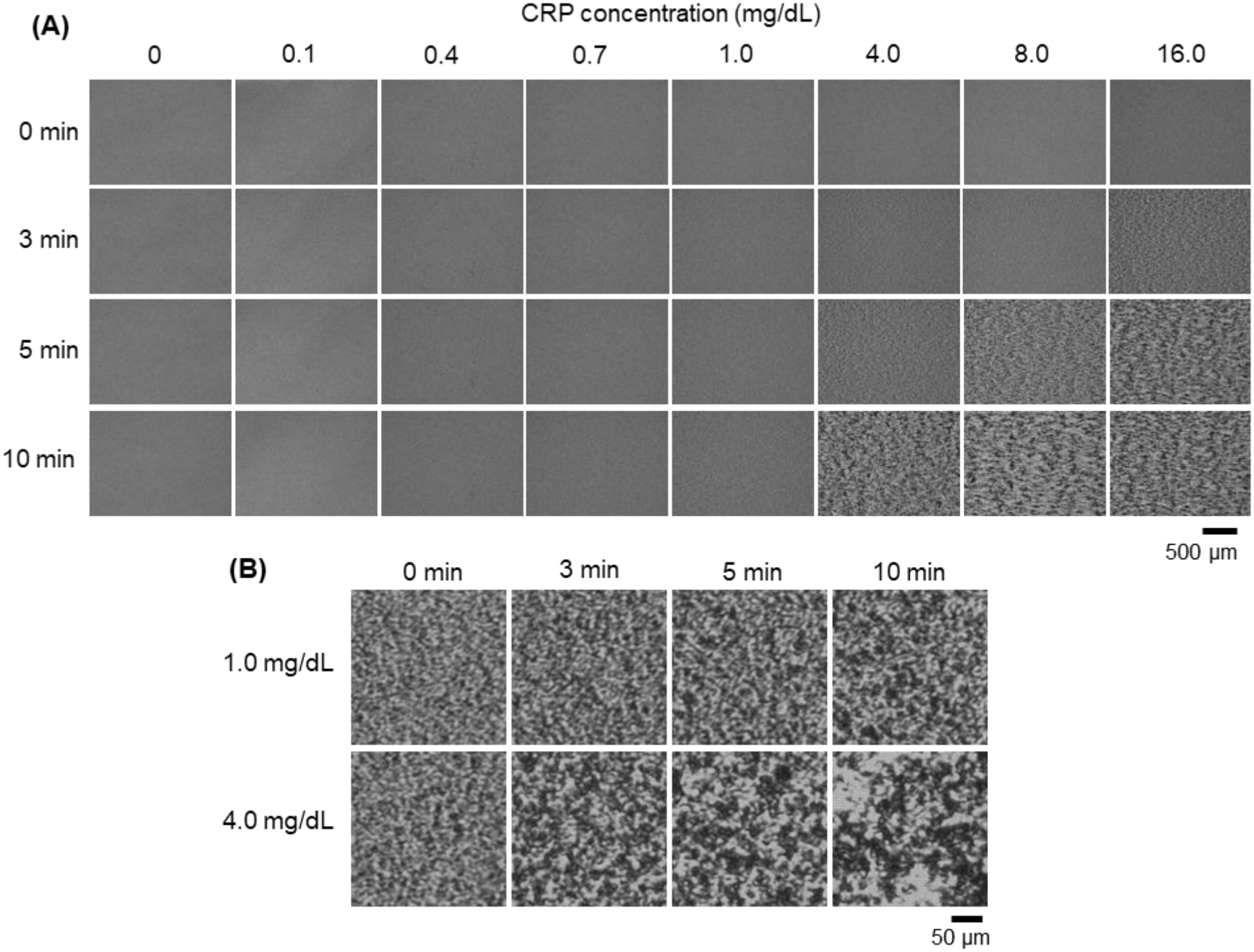
Images acquired with a microscopic device at 0, 3, 5, and 10 minutes for each concentration sample of CRP. (A) Full-field images (4208×3120 pixels) and (B) magnified region-of-interest images at 1.0 and 4.0 mg/dL (224×224 pixels).

In the previous report, Luo *et al.* extracted the number and area of particle clusters formed during latex agglutination from images captured by a holographic microscope to quantify the concentration of CPR in plasma.^22^ They demonstrated that the concentration of CRP can be predicted using machine learning, based on the morphological features of the number and area of particle clusters. Focusing on the morphological features of agglutination is a reasonable approach to quantifying visual information when latex agglutination has progressed to a stage at which clusters can be identified morphologically. On the other hand, we focused on the changes in contrast due to agglutination of latex particles can be observed in images even at the early stages when obvious cluster formation of latex particles is not yet morphologically distinctive. The contrast in the image should reflect the 2-dimensional mapping of light-scattering intensity of the latex dispersion at the microscopic level. Therefore, we focused on changes in contrast in image analysis.

To statistically analyze the changes in contrast in images as intensity features, the captured images were imported into ImageJ, and a 256-level intensity histogram was created for all pixels composing the full image (4208×3120 pixels). The pixel size was calculated to be 0.56 µm with the captured area of 2.356×1.747 mm. **Figure 3** shows the variation of histograms at 0, 3, 5, and 10 min for each CRP concentration. At 0 min, all samples exhibited a shape close to a unimodal distribution. However, for samples at 0.7 mg/dL or higher, the 10-min histogram changed to a shape closer to a bimodal distribution. The peak shifts towards intensity 0 (black) as the number and area of latex agglutinates with strong light scattering increase, while in regions where dispersed latex particles are diluted, the peak shifts towards intensity 256 (white), resulting in the bimodal distribution. Furthermore, even below 0.7 mg/dL, where no change was visually observed in the image, a change in histogram shape occurred. This demonstrates that histogram analysis reflects the occurrence of agglutination with higher sensitivity than visual observation in the image. Additionally, macroscopic observation of the latex dispersion could confirm the occurrence of agglutination at CRP concentrations of 4.0 mg/dL or higher. These observations indicate that the imaging with the microscopic device is more sensitive than macroscopic observation with the naked eye for detecting latex agglutination.

**Figure 3.**
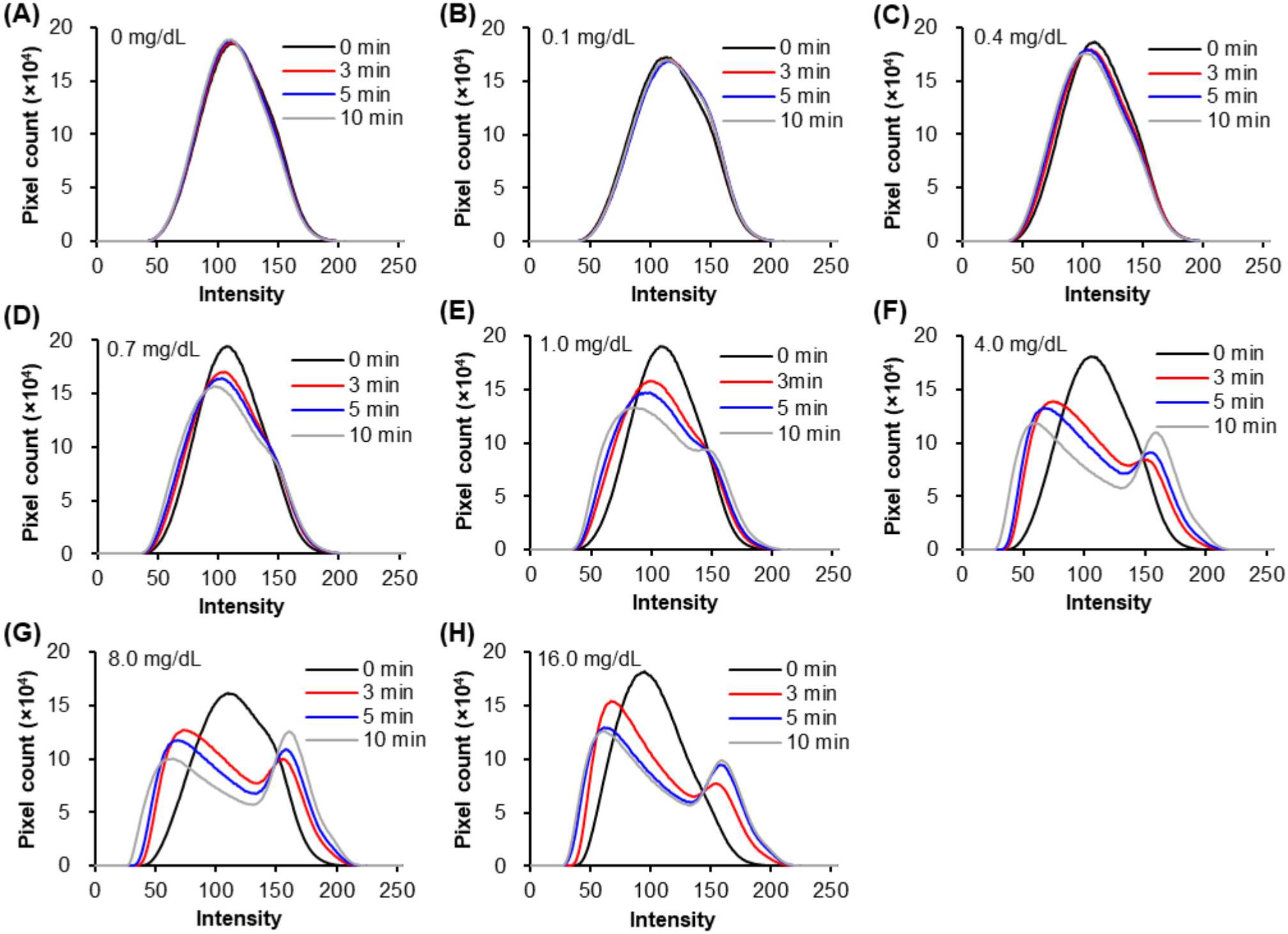
Changes in intensity histogram over time for each concentration sample.

The shift in histogram shape from a normal distribution to a bimodal distribution indicates that the pixel distribution is spreading in both directions toward the white areas with increased light transmittance and the black areas with decreased light transmittance, resulting in an increase in the standard deviation. Therefore, the standard deviation of the intensity distribution was set as a feature representing the progression of latex agglutination in the image, enabling quantification of the changes in the agglutination state. **Figure 4 (A)** plots the increase in standard deviation of intensity from the 0 min value (ΔSTDEV) over time for each sample. This result shows that the changes in ΔSTDEV over time depend on CRP concentrations within the range of 0 to 4.0 mg/dL. This demonstrates that the progression of the latex agglutination reaction in the low concentration range, which couldn’t be captured by visual changes in the image or changes in histogram shape, can be detected numerically. The similar time-dependent changes in ΔSTDEV within the 4.0–16.0 mg/dL range are thought to be due to the saturation of the latex agglutination response at high CRP concentrations, resulting in no further observable change. Plotting ΔSTDEV at 3, 5, and 10 min against CRP concentration showed an S-shaped curve that well fits the five-parameter logistic curves (**Figure 4 (B) and Table S2**). As the reaction time increases, the ΔSTDEV at low concentrations increases, but the ΔSTDEV at high concentrations saturates. Therefore, a reaction time of 5 minutes or less is considered appropriate for calculating CRP concentration from ΔSTDEV across a broad concentration range, from low to high. The 4PL or 5PL fits are widely used in immunoassays, which include ELISA and radioimmunoassay based on antigen-antibody reactions.^29,30^ In regions with low antigen concentrations, the signal does not change much because the amount of antigen bound to the antibody is too small. In the middle concentration range, the signal is proportionally increased by increasing the antigen concentration. At high concentrations, the signal does not change much or decrease (known as the hook effect) as the amount of antigen bound to the antibody saturates, even if the antigen concentration increases further. Similar to other immunoassays, it is reasonable to expect that the relationship between the change in signal due to latex agglutination, based on the binding equilibrium between the antigen and antibody, and the antigen concentration can be well approximated by a 5PL fit, in which the detection range of the antigen concentration depends on the dissociation constant of the antigen-antibody reaction. These experiments using qualitative latex reagent kits demonstrate that the visually assessed latex agglutination test can be replaced with quantitative testing by using this microimaging device and pixel analysis to convert images into numerical data.

**Figure 4.**
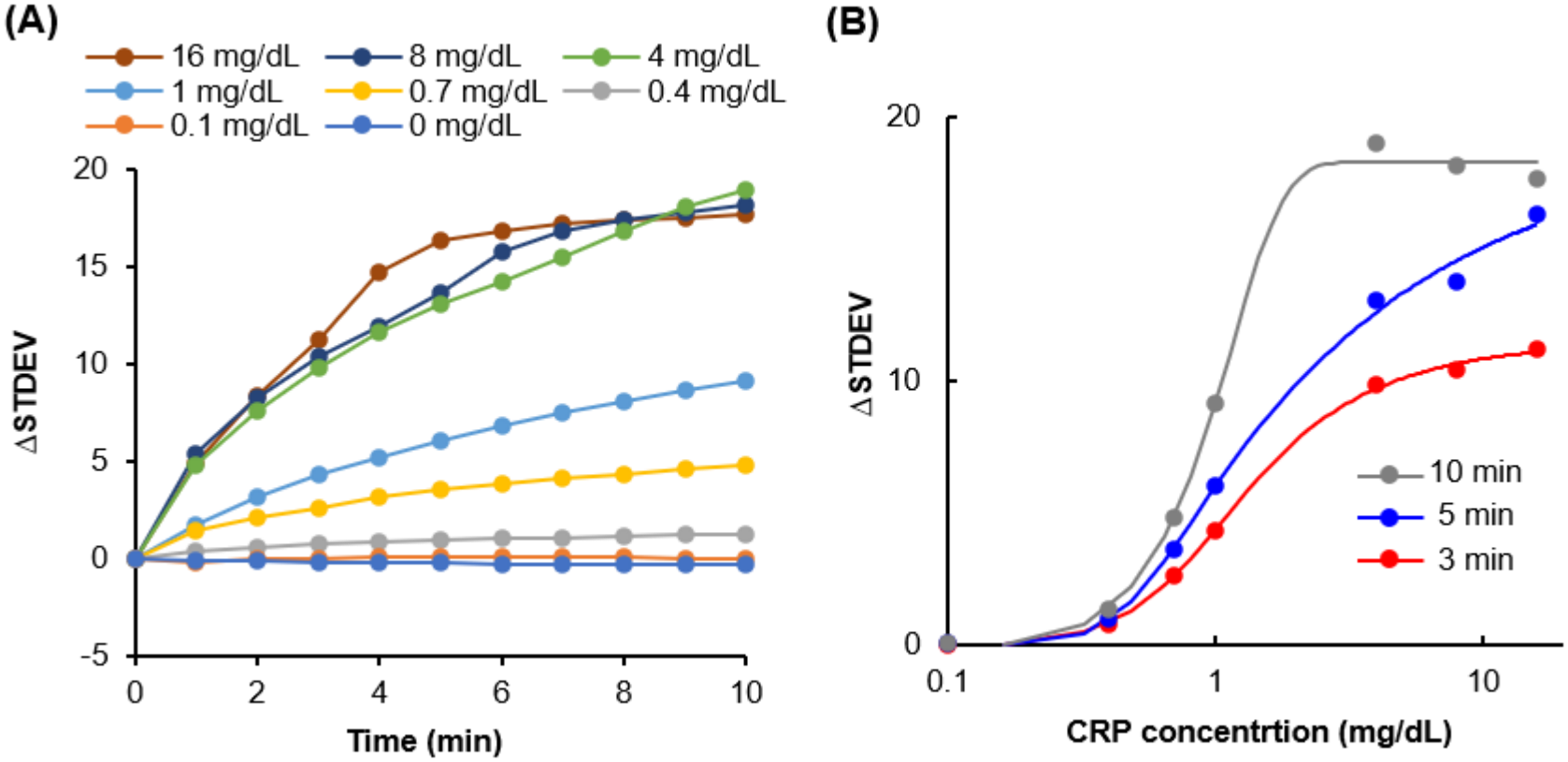
Analysis results of the agglutination reaction when using qualitative reagents. (A) Changes in standard deviation (ΔSTDEV) of the histogram of intensity and pixel count obtained from the analysis of images taken at 1-minute intervals for each CRP concentration sample. (B) 5PL fitting curves of the ΔSTDEV against CRP concentrations at 3, 5, and 10 min.

### 3.2 Quantification of agglutination reactions using quantitative reagent

To verify the applicability of the findings obtained using the qualitative reagent to quantitative reagent, a commercially available quantitative reagent kit (Nanopia® CRP) was also tested under similar experimental conditions. Unlike the qualitative reagent used above, the quantitative reagent is designed to measure CRP concentrations through turbidimetry or nephelometry using analytical instruments. As with the qualitative reagent, ΔSTDEV increased linearly over 5 min (**Figure S3**), and ΔSTDEV and CRP concentrations could be fitted using 5PL fit in the CRP concentration range of 0.1 to 12.0 mg/dL (**Figure 5 (A)**). **Figure 5 (B)** shows region-of-interest images (224×224 pixels) acquired at 0 and 5 min after mixing the latex reagent with the CRP test samples at concentrations of 0.3, 1, 3, 5, and 10 mg/dL. The changes in intensity distribution become more pronounced as the CRP concentration increases.

**Figure 5.**
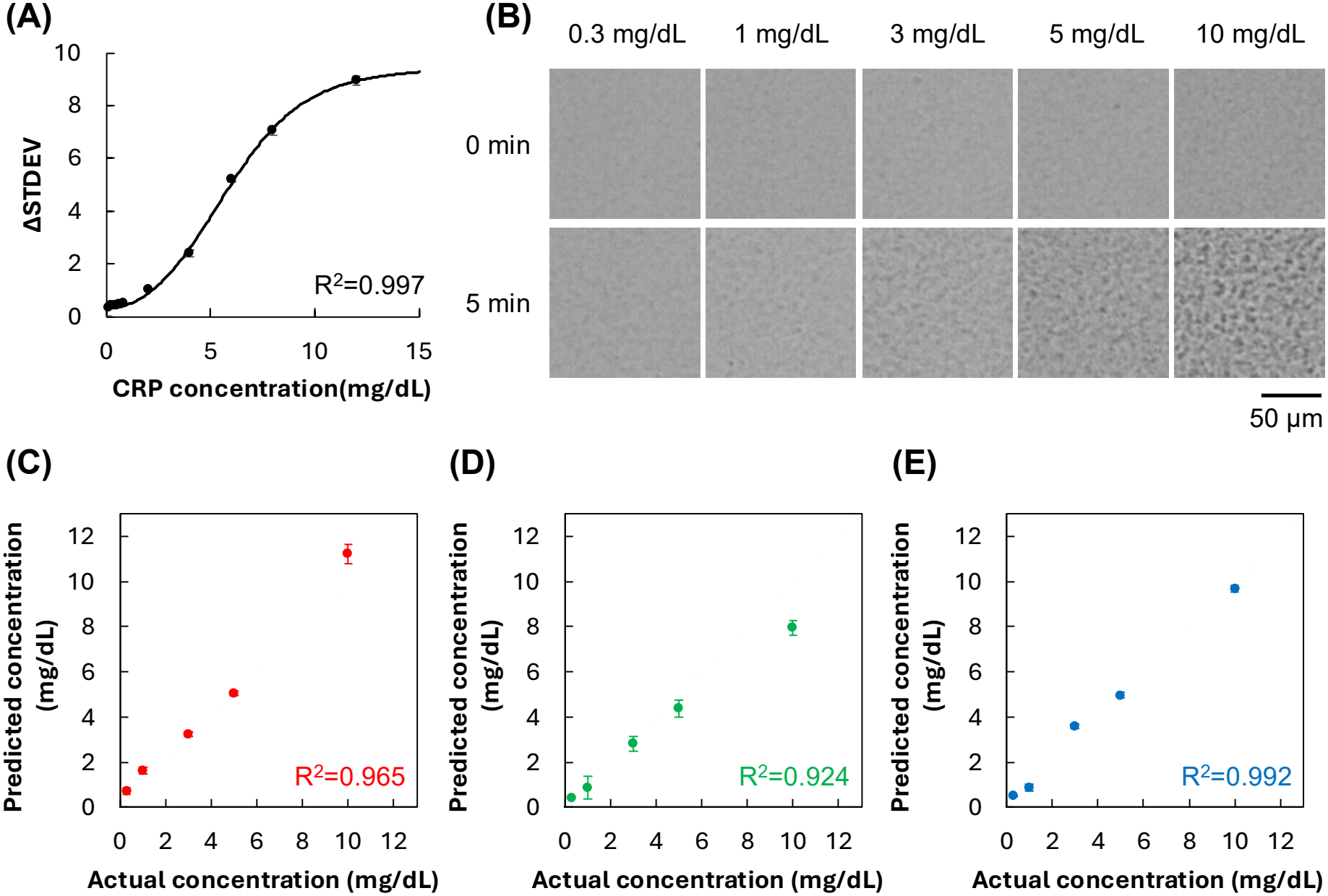
Image analysis results of the latex agglutination to quantify biomarker concentration using quantitative reagents. **(A)** 5PL fitting curve of the change in standard deviation of intensity (ΔSTDEV) against CRP concentration of standard solutions (n=3). **(B)** Example of region-of-interest images (224×224 pixels) acquired at 0 and 5 min after mixing the latex reagent with the CRP test samples of various concentrations. **(C)** Plots of correlation between true CRP concentration and calculated CRP concentration from the calibration curve (Model 0). The dotted line shows the theoretical value. **(D)** Plots of correlation between true CRP concentration and AI-predicted CRP concentration by deep learning using image data sets (Model 1). The dotted line shows the theoretical value. **(E)** Plots of correlation between true CRP concentration and AI-predicted CRP concentration by machine learning using feature data sets (Model 2). The dotted line shows the theoretical value.

Image data from the CRP samples were analyzed using three analytical models, and the accuracy of predicting CRP concentration was compared across the models. According to the standard interpretation of CRP levels,^31^ a level below 0.3 mg/dL is normal, while a level between 0.3 and 1.0 mg/dL is considered a normal or minor elevation. A CRP level of 1.0 to 10.0 mg/dL is considered a moderate elevation and is commonly associated with systemic inflammation. Furthermore, a level greater than 10.0 mg/dL is considered a significant elevation and is typically associated with acute bacterial infections, viral infections, systemic vasculitis, and major trauma. Therefore, in the evaluation of analytical models, we focused on prediction accuracy and precision at CRP levels of 0.3, 1, 3, 5, and 10 mg/dL, as these are including critical concentrations for the diagnostic category.

**Figure 5 (C)** shows the results of calculating the CRP concentration from the ΔSTDEV of the test sample using regression analysis with the standard curve with ΔSTDEV as a parameter, as shown in **Figure 5 (A)** and **Table S2**. **Table 1** summarizes the predicted CRP values of the test samples (true CRP concentration of 0.3, 1, 3, 5 and 10 mg/dL), the coefficient of variation (CV) and the bias, which represent the precision and accuracy of concentration prediction in three analytical methods. In this Model 0, a bias towards higher values was observed in the low concentration range below 1 mg/dL, and the coefficient of determination was 0.965, as shown in **Figure 5 (C)** and **Table 1**. In the low-concentration range of 1 mg/mL or less, the regression accuracy is considered to be low because this range is close to the lower asymptote of the 5PL fit. When a liner regression analysis was performed using only the low-concentration data (**Figure S4**), the measured value for the 0.3 mg/dL test samples was calculated to be 0.20±0.17 mg/dL. This calculated value is closer to the true value than that obtained using a 5PL model. This finding suggests that advanced image analysis and regression analysis using dataset of image data or ΔSTDEV and CRP concentration may enable more accurate concentration prediction.

**Table 1.** Precision and accuracy of CRP quantification of the test samples (true CRP concentration of 0.3, 1, 3, 5 and 10 mg/dL) in three analytical methods based on 5PL curve fitting, deep learning, and machine learning (n=3).

| Analytical model | True CRP concentration (mg/dL) | Calculated or predicted CRP concentration (mg/dL) | CV (%) | Bias (%) |
|---|---|---|---|---|
| Model 0 | 0.3 | 0.71±0.16 | 23.2 | 171.4±27.4 |
| 5PL curve fitting | 1 | 1.60±0.15 | 9.4 | 60.1±15.1 |
|  | 3 | 3.26±0.10 | 3.0 | 8.6±3.3 |
|  | 5 | 5.06±0.09 | 1.9 | 1.2±1.9 |
|  | 10 | 11.24±0.43 | 3.8 | 12.4±4.3 |
| Model 1 | 0.3 | 0.40±0.01 | 3.4 | 31.7±4.5 |
| Deep learning | 1 | 0.87±0.50 | 56.9 | -12.8±49.6 |
|  | 3 | 2.83±0.33 | 11.6 | -5.8±10.9 |
|  | 5 | 4.37±0.35 | 8.1 | -12.6±7.1 |
|  | 10 | 7.96±0.34 | 4.3 | -20.4±3.4 |
| Model 2 | 0.3 | 0.49±0.01 | 2.7 | 63.6±4.4 |
| Machine learning | 1 | 0.87±0.16 | 18.7 | -13.2±16.3 |
|  | 3 | 3.58±0.11 | 3.0 | 19.5±3.6 |
|  | 5 | 4.97±0.15 | 2.9 | -0.5±2.9 |
|  | 10 | 9.68±0.14 | 1.4 | -3.2±1.4 |

To improve methods for image analysis and regression analysis, we attempted to predict concentrations using an AI-assisted model. Model 1 predicts CRP concentration from difference image data acquired at 1 to 5 min using deep learning. The loss and mean absolute error (MAE) for the validation data stabilized at low levels after repeated epochs, indicating successful learning (**Figures S4 (A) and (B)**). As shown in **Figure 5 (D)** and **Table 1**, Model 1 could predict the CRP concentration with considerable accuracy (the coefficient of determination: 0.924), suggesting that deep learning can extract the image features that correlate with the CRP concentration. However, the coefficient of determination was lower than that of 5 PL fitting because of the bias to lower values with increasing the CRP concentration. In general, large amounts of data are required to achieve highly accurate results with deep learning-based AI models. Further improvement in prediction accuracy can be expected by training the AI on more training data.

Model 2 is a neural network trained using a feature dataset of ΔSTDEV at the 1-5 minute time points, across various CRP concentration. After repeated epochs, the loss and MAE for the training and validation data decrease to low levels, indicating successful learning (**Figures S4 (C) and (D)**). This model showed the highest coefficient of determination (R^2^=0.992), and relatively low CV and bias (**Figure 5 (E)** and **Table 1**). Model 2, which was trained using the standard deviation of the histogram, can accurately predict CRP concentrations, which supports the idea that the standard deviation of the histogram is a suitable feature for quantitatively analyzing latex agglutination from image data.

### 3.3 Correlation analysis with the conventional turbidimetry

Finally, for plasma samples spiked with varying concentrations of CRP, we compared the CRP concentration predicted by the AI-assisted model with those determined by a standard turbidimetric method based on absorbance measurements. In the absorbance-based turbidimetry, the concentration of CRP was calculated by the calibration curve shown in **Figure S6**. The data was analyzed by a Passing-Bablok regression which is a non-parametric regression analysis method to evaluate the degree of agreement between two sting methods. The Passing-Bablok regression line for deep learning model (Model 1) indicates underestimation at high CRP concentrations (slope=0.868, intercept=-0.012) (**Figure S7)**. This tendency agrees with the result observed in the evaluation of model’s accuracy showing a low-biased value at high CRP concentrations (**Figure 5 (D)**, **Table 1**). In contrast, the Passing-Bablok regression line for machine learning model (Model 2) indicates high concordance with a conventional turbidimetric method based on absorbance measurements (slope=1.026, intercept=0.078) (**Figure 6)**.

**Figure 6.**
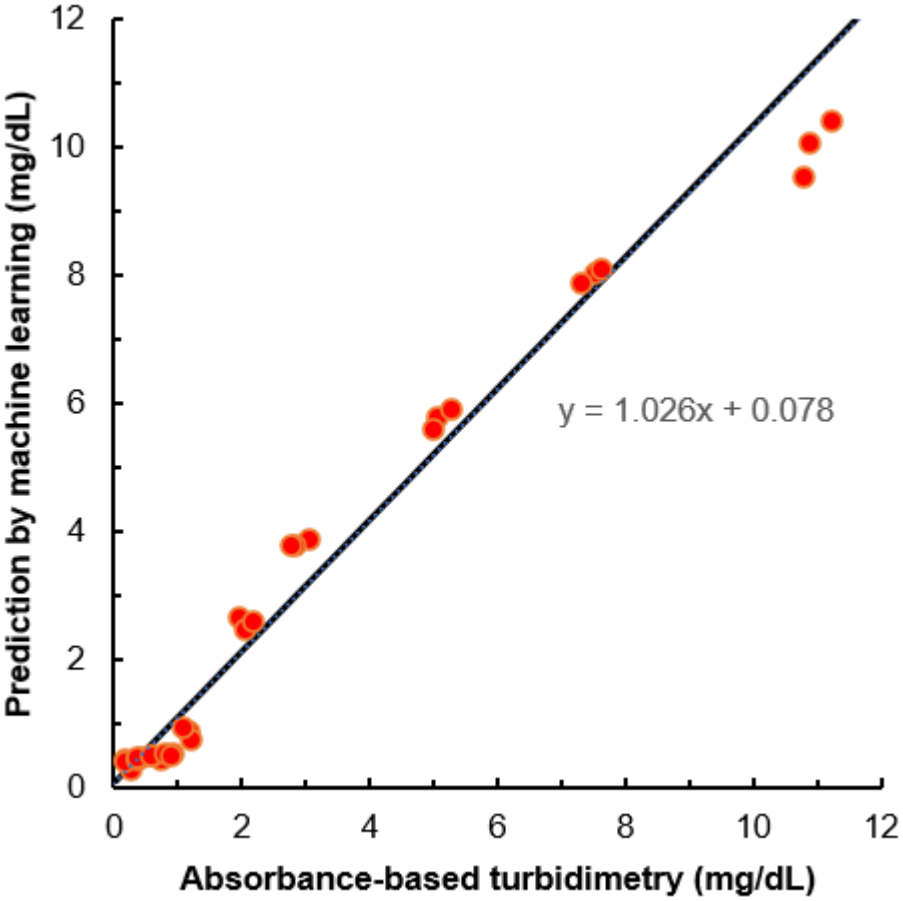
Passing-Bablok regression line showing the association between latex agglutination assays based on the machine learning-assisted image analysis (Model 2) and turbidimetry based on absorbance measurement.

Advancements in image recognition technology using AI are expected to increase the use of image data in POCT.^18, 19^ While smartphone cameras are attractive as mobile devices for recording images for POCT, their resolution is insufficient for capturing high-resolution images at the microscopic level. Therefore, images captured with a smartphone camera may not be able to detect cluster formation and contrast changes due to latex particle agglutination with greater sensitivity than visual assessment. Conversely, conventional optical microscopes offer much higher resolution than the human eye, but they are not portable enough for POCT. In response to these challenges, the development of smartphone-based microscopes progresses.^32,33^ Given these situations, quantitative analysis methods for microscope-level images are expected to become increasingly important in the future. We successfully extracted the intensity standard deviation as a feature to quantify latex agglutination from the images. Using an AI trained on this feature, we were able to predict biomarker concentrations with high accuracy. Since this feature value can be calculated using the standard histogram algorithm of open-source software ImageJ, this analysis model is considered highly versatile and can be standardized. Image data can be acquired in approximately 5 min after mixing the sample with the latex reagents. This image data will then be transmitted wirelessly to a cloud server, where the prediction results from the trained AI are expected to be returned to the clinical test site within 1 min. Therefore, the total time required for testing using the present method is estimated to be less than 10 min.

Many latex reagents for various biomarkers, including CRP, are commercially available. The conventional latex agglutination assay, which uses absorbance-based turbidimetry, allows the sensitivity and dynamic range to vary according to the size of the latex particles.^34–36^ Latex particles with a diameter around 100 nm enable the quantification of analyte even at high concentrations based on turbidity changes. However, the sensitivity and quantitative accuracy in the low-concentration range is low because the agglutination reaction involving small particles proceeds slowly, and the associated turbidity change is minimal when the analyte concentration is low. Conversely, larger latex particles exhibit a significant turbidity change at low analyte concentrations, offering superior sensitivity and quantitative performance in the low-concentration range. However, with large particles, the change in turbidity steeply saturates at high analyte concentrations, making quantitative analysis difficult. To overcome the trade-off in detection sensitivity and dynamic range depending on particle size, a dual-particle system containing two populations of latex particles with different size distribution has been proposed.^35,36^ Nanopia® CRP employs a dual-particle system containing small particle (average diameter of 106.5 nm) and small ratio of large particles **(Figure S8 (A)**). However, the change in ΔSTDEV at low CRP concentrations of 1 mg/dL or less was small when it is applied to our image-based latex agglutination assay as shown in **Figure 5 (A)**. To improve the sensitivity at low CRP concentrations, we preliminarily confirmed that mixing a quantitative latex reagent (I-Gear Pro CRP, Sanwa Kagaku Kenkyusho, Co., Ltd.) containing larger particles (313.4 nm in average diameter) (**Figure S8 (B)**) with Nanopia® CRP results in an enhanced change in standard deviation at low CRP concentrations in the image-based assay (**Figures S9 (A)** and **S9 (B)**). The limit of detection, calculated using the three-sigma method of blank measurement, was 0.008 mg/dL (**Figure S9 (B)**). The mixture of two latex reagents with different particle sizes enabled the prediction of CRP levels, including concentrations as low as 0.15 mg/dL, using machine learning (Model 2) with a high coefficient of determination (R^2^=0.986) (**Figure S9 (C)**). This dynamic range covers the standard upper limit level of the shared reference interval (0-0.14 mg/dL), which is based on the central 95% of the healthy Japanese population.^37^ A systematic investigation into the optimal size and mixing ratio of latex particles of different sizes for image-based quantification is expected to lead to further improvements in sensitivity and quantitative accuracy.

At this stage, the proof-of-concept has been conducted using images obtained an experimental prototype device, and the samples evaluated did not include clinical specimens from patients. To advance the practical performance evaluation of this image-based latex agglutination method, it is necessary to develop POCT devices equipped with wireless data communication functionality. These devices will facilitate further evaluations using clinical specimens for clinical diagnosis.

## 4. Conclusions

A portable microscopic observation device incorporating an imaging sensor was prototyped to capture microscopic digital images of latex agglutination at the point of care. By comparing image changes across different CRP concentrations and reaction times, we extracted the standard deviation of the pixel intensity histogram as a feature to quantify latex particle agglutination. CRP concentration can be quantified using a calibration curve relating CRP concentration to the standard deviation of the intensity histogram. Furthermore, the use of a machine learning model trained on these intensity features enabled more accurate predictions of CRP concentration. These findings can be applied to the quantification of many other biomarkers measured based on the principle of particle agglutination immunoassay. The importance of adapting biomarker measurements for POCT is growing. This image-based particle agglutination approach with high portability and quantitative accuracy will significantly improve biomarker testing in POC settings.

## Supporting Information

The mixing amounts of each solution in an agglutination reaction using a qualitative reagent (CRP Test A kit), customized portable microscopic device, preparation of data sets and construction of AI-assisted models, parameters for the 5PL fit, changes in standard deviation (ΔSTDEV) of the histogram of intensity and pixel count obtained from the analysis of images taken at 1-minute intervals for each CRP concentration sample, linear fitting of the change in standard deviation of intensity (ΔSTDEV) against CRP concentrations at 0.8 mg/dL or below (n=3), loss and mean absolute error (MAE) versus epoch for training and validation sets, calibration curve in absorbance-based turbidimetry using Nanopia® CRP, Passing-Bablok regression line showing the association between latex agglutination assays based on the deep learning-assisted image analysis (Model 1) and turbidimetry based on absorbance measurement, size distribution of the latex reagents measured by dynamic light scattering, image analysis data regarding the performance of CRP quantification using a mixture of Nanopia® CRP and I-Gear Pro CRP (S) latex reagents.

## Conflict of interest

This study was funded by Nanotheta Co., Ltd. AY, KT, ST and KS are the inventors of the patent application related to the particle agglutination immunoassay using microimaging and Nanotheta Co., Ltd. is the applicant of the patent application.

## Acknowledgements

The authors thank IDDK Co. Ltd. for providing a customized AminoME imaging unit with a lens and Sanwa Kagaku Kenkyusho Co., Ltd. for providing latex reagents. The authors also thank Areaportal Co. Ltd. for their cooperation in providing server computer and AI workstation for image analysis, as well as for their advice and discussions on this research.

## Table of Contents

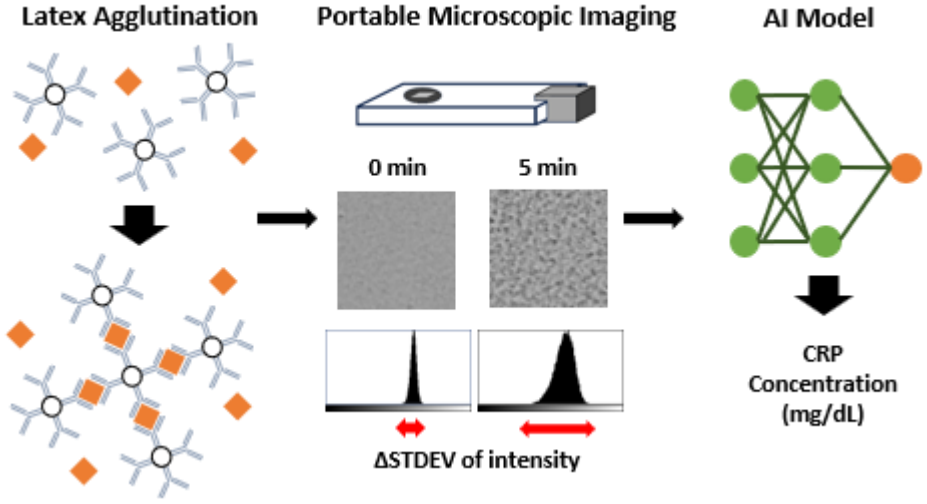

## Notes

### Funding

- Nanotheta Co., Ltd. Tokyo, JP

## References

1. Bhaiyya, M.; Panigrahi, D.; Rewatkar, P.; Haick, H. Role of Machine Learning Assisted Biosensors in Point-of-Care-Testing For Clinical Decisions. ACS Sens. 2024, 9(*9*), 4495–4519. doi: 10.1021/acssensors.4c01582.

2. Shang, M., J. Guo, and J. Guo. Point-of-care testing of infectious diseases: recent advances. Sens. Diagn. 2023, 2(*5*), 1123–1144.

3. Christodouleas, D. C.; Kaur, B.; Chorti, P. From Point-of-Care Testing to eHealth Diagnostic Devices (eDiagnostics). ACS Cent. Sci. 2018, 4(*12*), 1600–1616. DOI: 10.1021/acscentsci.8b00625.

4. Stace, L.B. (2022). Point-of-Care Testing in Primary Care. In: *Pediatric Diagnostic Labs for Primary Care: An Evidence-based Approach*, John, R.M. (eds); Springer, 2022; pp. 135–169. DOI: 10.1007/978-3-030-90642-9_5.

5. Patel, K.; Suh-Lailam, B. B. Implementation of point-of-care testing in a pediatric healthcare setting. Crit. Rev. Clin. Lab. Sci. 2019, 56(*4*), 239–246. DOI: 10.1080/10408363.2019.1590306.

6. Vealan, K.; Joseph, N.; Alimat, S.; Karumbati, A. S.; Thilakavathy, K. Lateral flow assay: a promising rapid point-of-care testing tool for infections and non-communicable diseases. Asian Biomed. (Res. Rev. News), 2023, 17(*6*), 250–266. DOI: 10.2478/abm-2023-0068.

7. Sun, Q.; Zheng, W.; Lin, C.; Shen, D. A Low-Cost Micro-Volume Nephelometric System for Quantitative Immunoagglutination Assays. Sensors (Basel), 2018, 19(*20*), 4359. DOI: 10.3390/s19204359.

8. Estrela, P.; Koczula K. M.; Gallotta, A. Lateral flow assays. Essays Biochem. 2016, 60 (*1*), 111–120. DOI: 10.1042/EBC20150012.

9. Musiani, M.; Venturoli, S.; Gallinella, G.; Zerbini, M. Qualitative PCR–ELISA protocol for the detection and typing of viral genomes. Nat. Protoc. 2007, 2, 2502–2510.

10. Wang, W.; Li, J.; Dong, C.; Li, Y.; Kou, Q.; Yan, J.; Zhang, L. Ultrasensitive ELISA for the detection of hCG based on assembled gold nanoparticles induced by functional polyamidoamine dendrimers. Anal. Chim. Acta. 2018, 1042, 116–124.

11. Tang, D.; Cui, Y.; Chen, G. Nanoparticle-based immunoassays in the biomedical field. Analyst, 2013, 138(*4*), 981–990. DOI: 10.1039/c2an36500f.

12. Heydari-Bafrooei, E; Ensafi, A. A. Nanomaterials-based biosensing strategies for biomarkers diagnosis, a review, Biosens. Bioelectron. X, 2023, 13, 100245, doi: 10.1016/j.biosx.2022.100245.

13. Hu, R.; Sou, K.; Takeoka, S. A rapid and highly sensitive biomarker detection platform based on a temperature-responsive liposome-linked immunosorbent assay, Sci. Rep. 2020, 10(*1*), 18086, DOI: 10.1038/s41598-020-75011-x.

14. Xia, Y.; Shen, H.; Zhu, Y.; Xu, H.; Li, Z.; Si, J. A sensitive three monoclonal antibodies based automatic latex particle-enhanced turbidimetric immunoassay for Golgi protein 73 detection. Sci. Rep. 2017, 7, 40090. DOI: 10.1038/srep40090.

15. Von Lode, P. Point-of-care immunotesting: Approaching the analytical performance of central laboratory methods. Clin Biochem. 2005, 38(*7*), 591–606. DOI: 10.1016/j.clinbiochem.2005.03.008.

16. Warsinke, A. Point-of-care testing of proteins. Anal. Bioanal. Chem. 2009, 393, 1393–1405. doi: 10.1007/s00216-008-2572-0.

17. Pohanka, M. Diagnoses Based on C-Reactive Protein Point-of-Care Tests. Biosensors, 2022, 12(*5*), 344. doi: 10.3390/bios12050344.

18. Lee, S; Park, J.S.; Woo, H.; Yoo, Y.K.; Lee, D.; Chung, S.; Yoon, D.S.; Lee, K.B.; Lee, J. H. Rapid deep learning-assisted predictive diagnostics for point-of-care testing. Nat. Commun. 2024, 15(1), 1695. DOI: 10.1038/s41467-024-46069-2.

19. Han, G. R.; Goncharov, A.; Eryilmaz, M.; Ye, S.; Palanisamy, B.; Ghosh, R.: Lisi, F.; Rogers, E.; Guzman, D.; Yigci, D.; Tasoglu, S.; Di Carlo, D.; Goda, K.; McKendry, R. A.; Ozcan, A. Machine learning in point-of-care testing: innovations, challenges, and opportunities. Nat. Commun. 2025, 16(*1*), 3165. DOI: 10.1038/s41467-025-58527-6.

20. Pak, O. S.; Pietrzyk, K.; Ly, A.; Maldonado-Liu, A.; Fukuoka, S.; Kim, U. Quantification of a latex agglutination assay for bacterial pathogen detection in a low-cost capillary-driven fluidic platform. 2016 IEEE Global Humanitarian Technology Conference (GHTC), 2016, 765–769. DOI: 10.1109/GHTC.2016.7857364.

21. Ivanov, P.A.; Lyashko, A.V.; Ionov, S.A.; Shcherbinin, D. N.; Rudneva, I. A.; Shilov, A. A.; Bunkova, N.I.; Shmarov, M. M.; Timofeeva, T. A. Latex Agglutination as an Alternative to the Hemagglutination Reaction of Influenza Viruses. Mol. Biol. 2023, 57, 913–920. DOI: 10.1134/S0026893323040088.

22. Luo, Y.; Joung, H. A.; Esparza, S.; Rao, J.; Garner, O.; Ozcan, A. Quantitative particle agglutination assay for pointof-care testing using mobile holographic imaging and deep learning. Lab. Chip, 2021, 21, 3550. DOI: 10.1039/d1lc00467k.

23. Potter, C. J.; Hu, Y.; Xiong, Z.; Wang, J.; McLeod, E. Point-of-care SARS-CoV-2 sensing using lens-free imaging and a deep learning-assisted quantitative agglutination assay. Lab. Chip, 2022, 22(*19*), 3744–3754. DOI: 10.1039/d2lc00289b.

24. Liang, J.; Zhang, W.; Qin, Y.; Li, Y.; Liu, G. L.; Hu, W. Applying machine learning with localized surface plasmon resonance sensors to detect SARS-CoV-2 particles. Biosensors (Basel), 2022, 12(*3*), 173. DOI: 10.3390/bios12030173.

25. Chollet, F. Xception: Deep Learning with Depthwise Separable Convolutions. 2017 IEEE Conference on Computer Vision and Pattern Recognition (CVPR), Honolulu, HI, USA, 2017, pp. 1800–1807, DOI: 10.1109/CVPR.2017.195.

26. Kingma, D. P.; Ba, J. Adam: A method for stochastic optimization. arXiv preprint arXiv*:1412*.6980, 2014.

27. Huber, P. J. Robust estimation of a location parameter, Ann. Math. Statist. 1964, 35(*1*), 73–101. DOI: 10.1214/aoms/1177703732

28. Nanopia® CRP package insert. https://www.sekisuimedical-csc.com/product/arthritis/__icsFiles/afieldfile/2017/02/20/301C201701.pdf (November 27, 2026)

29. O’Connell, M. A.; Belanger, B. A.; Haaland, P. D. Calibration and assay development using the four-parameter logistic model. Chemometr. Intell. Lab. Syst. 1993, 20(2), 97–114.

30. Jones, G.; Wortberg, M.; Kreissig, S. B.; Bunch, D. S.; Gee, S. J.; Hammock, B. D.; Rocke, D. M. Extension of the four-parameter logistic model for ELISA to multianalyte analysis. J. Immunol. Methods, 1994, 177(1-2), 1–7. doi: 10.1016/0022-1759(94)90136-8.

31. Singh, B.; Goyal, A.; Patel, B.C. C-reactive protein: clinical Relevance and interpretation. In: StatPearls [Internet], StatPearls Publishing, Treasure Island (FL), 2025. https://www.ncbi.nlm.nih.gov/books/NBK441843/

32. Huang, X.; Xu, D.; Chen, J.; Liu, J.; Li, Y.; Song, J.; Ma, X.; Guo, J. Smartphone-based analytical biosensors. Analyst, 2018, 143(22), 5339–5351.

33. Xiao, M.; Tian, F.; Liu, X.; Zhou, Q.; Pan, J.; Luo, Z.; Yang. M.; Yi, C. Virus detection: from state-of-the-art laboratories to smartphone-based point-of-care testing. Advanced Science, 2022, 9(17), 2105904.

34. Ortega-Vinuesa, J. L.; Bastos-González, D. A review of factors affecting the performances of latex agglutination tests. J. Biomater. Sci. Polym. Ed. 2001, 12(*4*), 379–408. doi: 10.1163/156856201750195289.

35. Cölfen, H.; Völkel, A.; Eda, S.; Kobold, U.; Kaufmann, J.; Puhlmann, A.; Göltner, C; Wachernig, H. Mechanism of nanoparticle-enhanced turbidimetric assays applying nanoparticles of different size and immunoreactivity. Langmuir, 2022, 18(*20*), 7623–7628.

36. Liu, Y.; Li, M.; Zhang, H.; Gao, L.; Liu, J.; Zhu, X.; Li, C.; Liu, S.; Hou, Y.; Xu, J. Preparation and characterization of c-reactive protein dual-particle latex-enhanced immunoturbidimetric reagents. BME Front. 2024, 5, 0085. doi: 10.34133/bmef.0085.

37. The shared reference interval defined by the Japanese Committee for Clinical Laboratory Standards (JCCLS), https://www.jccls.org/wp-content/uploads/2022/10/kijyunhani20221031.pdf (2026.12.07)

