## Supplementary material for "Quantitative particle agglutination immunoassay using microimaging and artificial intelligence-assisted image analysis for point-of-care biomarker testing": Figure S1, Figure S2, Figure S3, Figure S4, Figure S5, Figure S6, Figure S7, Figure S8, Figure S9, Table S1, Table S2

†These authors contributed equally to this work. *takeoka@waseda.jp, soukei@aoni.waseda.jp

**Table S1.** The mixing amounts of each solution in an agglutination reaction using a qualitative reagent (CRP Test A kit).

| CRP concentration in sample (mg/dL) | CRP solution concentration (mg/dL) | CRP solution (µL) | Buffer solution (µL) | Latex reagent (µL) |
|---:|---:|---:|---:|---:|
| 0 | 0 | 1 | 12.5 | 12.5 |
| 0.1 | 0.1 | 1 | 12.5 | 12.5 |
| 0.4 | 0.4 | 1 | 12.5 | 12.5 |
| 0.7 | 0.7 | 1 | 12.5 | 12.5 |
| 1 | 1 | 1 | 12.5 | 12.5 |
| 4 | 4 | 1 | 12.5 | 12.5 |
| 8 | 4 | 2 | 11.5 | 12.5 |
| 16 | 4 | 4 | 9.5 | 12.5 |

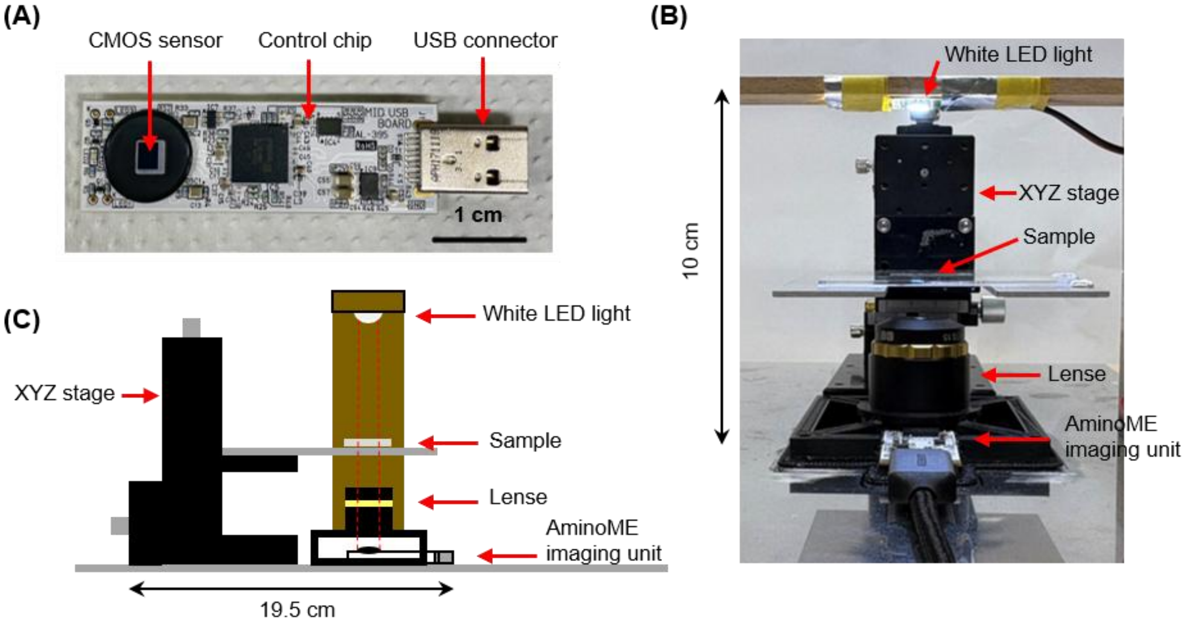


**Figure S1.** Customized portable microscopic device for an image-based particle agglutination immunoassay. (A) Appearance of the AminoME imaging unit, (B) Appearance of assembled microscopic device, (C) Cross-section of the microscopic device.

### (A) Preparation of datasets

**Model 1: Image datasets for deep learning**
Divided the original image (4208 x 3120 pix) into 234 segmented images (224 x 224 pix)

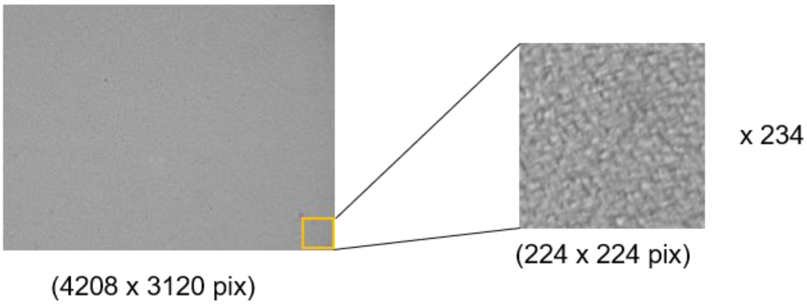



**Model 2: Feature value dataset obtained from the segmented images (224 x 224 pix)**

5 data : $\Delta STDEV_1$～$\Delta STDEV_5$
($\Delta STDEV_X = STDEV_{Xmin} - STDEV_{0min}$)

### (B) Construction of each model

- **Model 1: Deep learning using image data**

```
inputs = layers.Input(shape=(224, 224, 6))

x = delta_layer(inputs)

x= layers.RandomFlip("horizontal_and_vertical")(x)

x = layers.Conv2D(
    16, 5, strides=2, padding="same", use_bias=False
)(x)
x = layers.BatchNormalization()(x)
x = layers.Activation("relu")(x)
x = layers.MaxPooling2D()(x)

for filters in (32, 64, 96):
    x = layers.SeparableConv2D(
        filters, 3, padding="same", use_bias=False,
        depthwise_regularizer=l2(1e-4),
        pointwise_regularizer=l2(1e-4)
    )(x)
    x = layers.BatchNormalization()(x)
    x = layers.Activation("relu")(x)
    x = layers.MaxPooling2D()(x)
x = layers.GlobalAveragePooling2D()(x)
x = layers.Dense(
    64, activation="relu", kernel_regularizer=l2(1e-4)
)(x)
x = layers.Dropout(0.30)(x)
outputs = layers.Dense(1, activation="linear")(x)

model = Model(inputs, outputs)
```

- **Model 2: Machine learning using feature value**

```
model= Sequential([
    layers.Input(shape=(5,)),
    layers.Dense(
        16, activation="relu", kernel_regularizer=l2(1e-4)
    ),
    layers.Dropout(0.10),
    layers.Dense(
        8, activation="relu", kernel_regularizer=l2(1e-4)
    ),
    layers.Dense(1, activation="linear")
])
```

**Figure S2.** Preparation of data sets and construction of AI-assisted models

**Table S2** Parameters for the 5PL fit.

| | $y = d + \frac{a-d}{(1+(\frac{x}{c})^b)^e}$ | | | | | |
| --- | --- | --- | --- | --- | --- | --- |
| Corresponding Figure | a | b | c | d | e | $R^2$ |
| Fig. 4 (B) 3 min | -0.093498 | 2.53790 | 0.76568 | 11.43057 | 0.44919 | 0.999 |
| Fig. 4 (B) 5 min | -0.066040 | 3.91819 | 0.47969 | 19.18920 | 0.12887 | 0.996 |
| Fig. 4 (B) 10 min | -0.18827 | 2.30790 | 3.61569 | 18.26447 | 14.06856 | 0.998 |
| Fig. 5 (A) | 9.49681 | -4.49373 | 7.88708 | 0.30449 | 0.44709 | 0.997 |

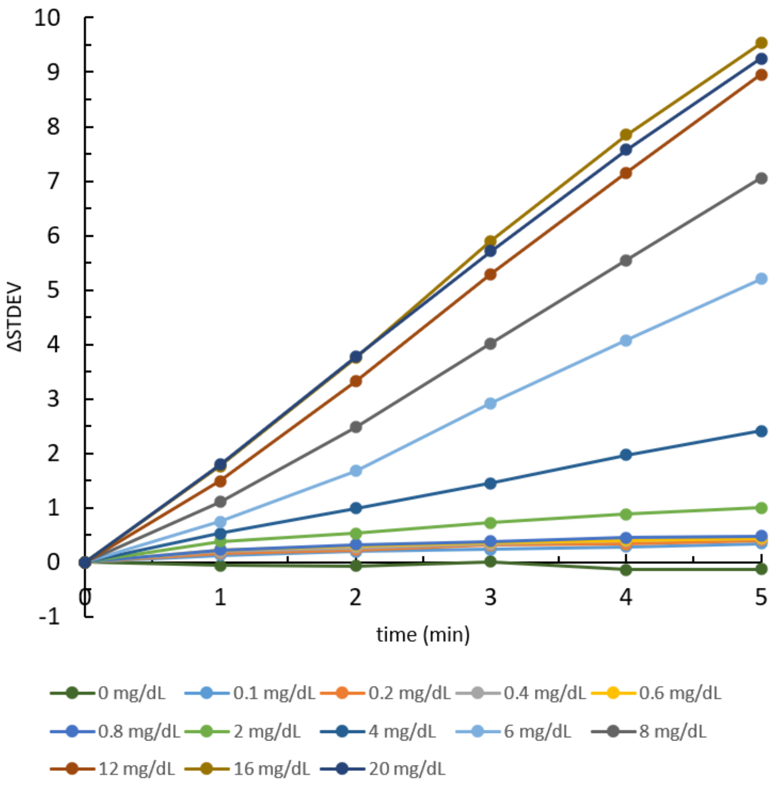


**Figure S3.** Changes in standard deviation (ΔSTDEV) of the histogram of intensity and pixel count obtained from the analysis of images taken at 1-minute intervals for each CRP concentration sample. Quantitative reagent (Nanopia® CRP) was used in this measurement.

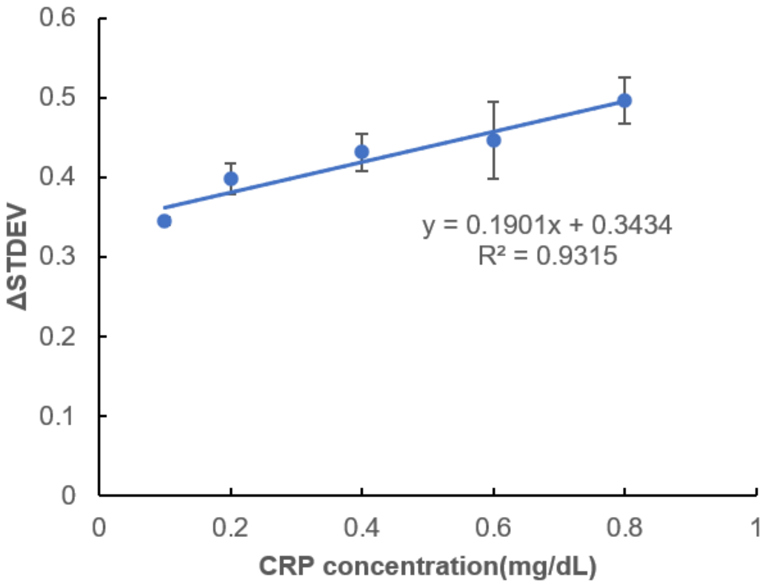


**Figure S4.** Linear fitting of the change in standard deviation of intensity (ΔSTDEV) against CRP concentrations at 0.8 mg/dL or below (n=3).

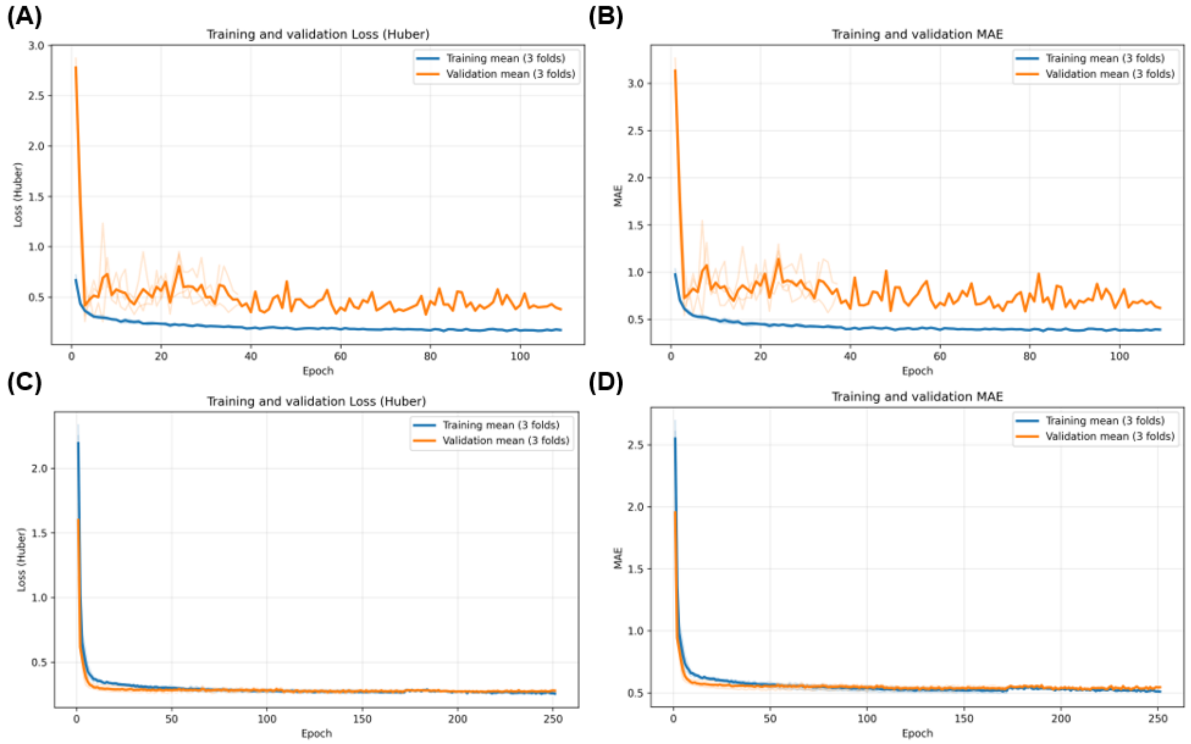


**Figure S5.** Loss and mean absolute error (MAE) versus epoch for training and validation sets. (A) Loss in deep learning-based Model 1, (B) MAE in deep learning-based Model 1, (C) Loss in machine learning-based Model 2, and (D) MAE in machine learning-based Model 2.

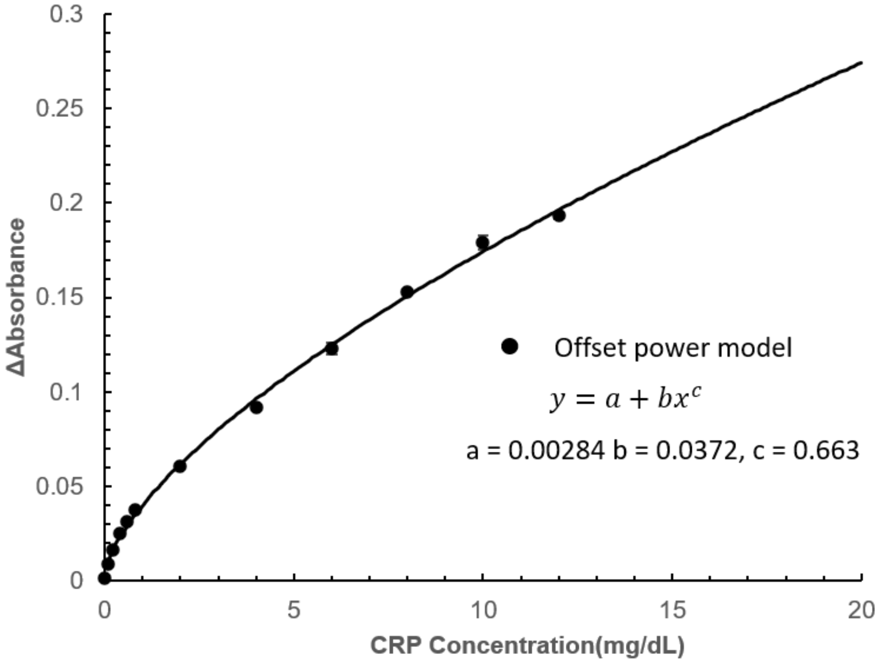


**Figure S6.** Calibration curve in absorbance-based turbidimetry using Nanopia® CRP.

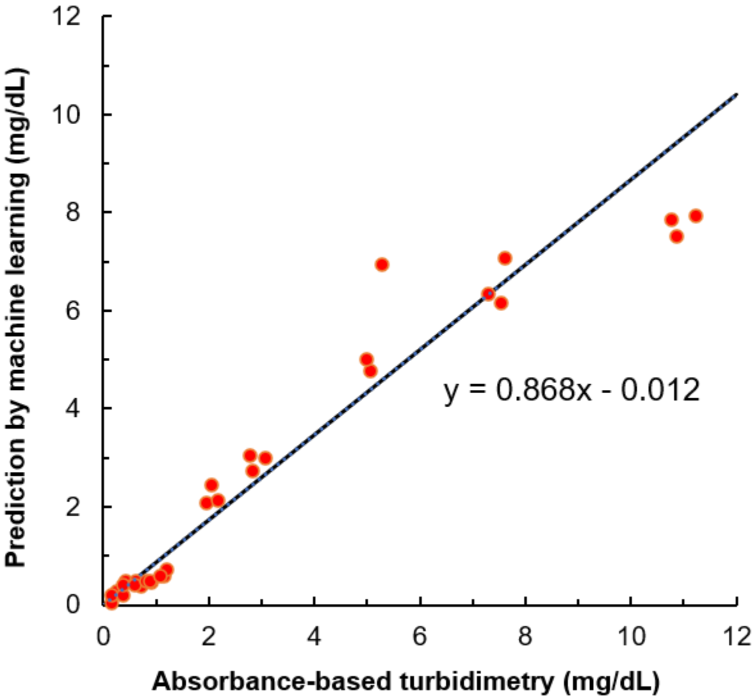


**Figure S7.** Passing-Bablok regression line showing the association between latex agglutination assays based on the deep learning-assisted image analysis (Model 1) and turbidimetry based on absorbance measurement.

**(A) Nanopia® CRP**

| | Mean |
| --- | --- |
| Z-Average (nm) | 106.5 |
| Polydispersity Index | 0.022 |

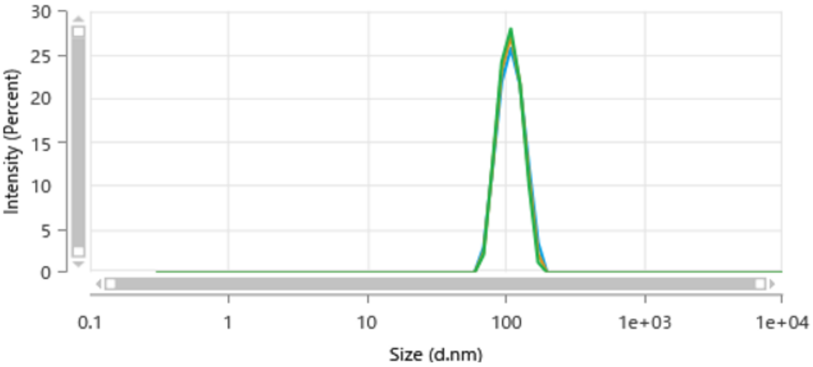


**(B) I-Gear Pro CRP (S)**

| | Mean |
| --- | --- |
| Z-Average (nm) | 313.4 |
| Polydispersity Index | 0.033 |

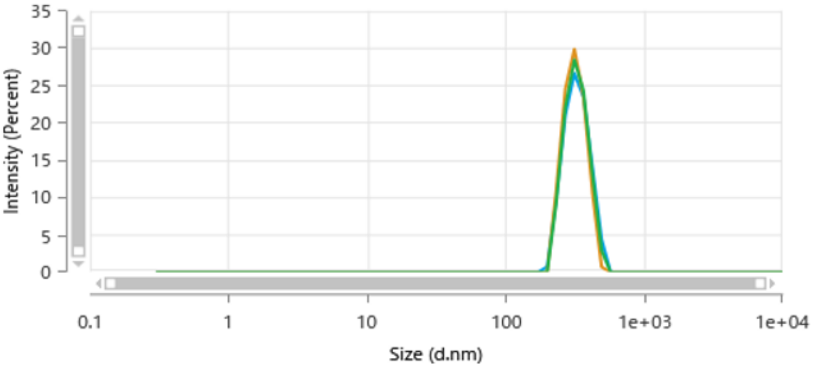


**Figure S8.** Size distribution of the latex reagents measured by dynamic light scattering. (A) Nanopia® CRP, and (B) I-Gear Pro CRP (S).

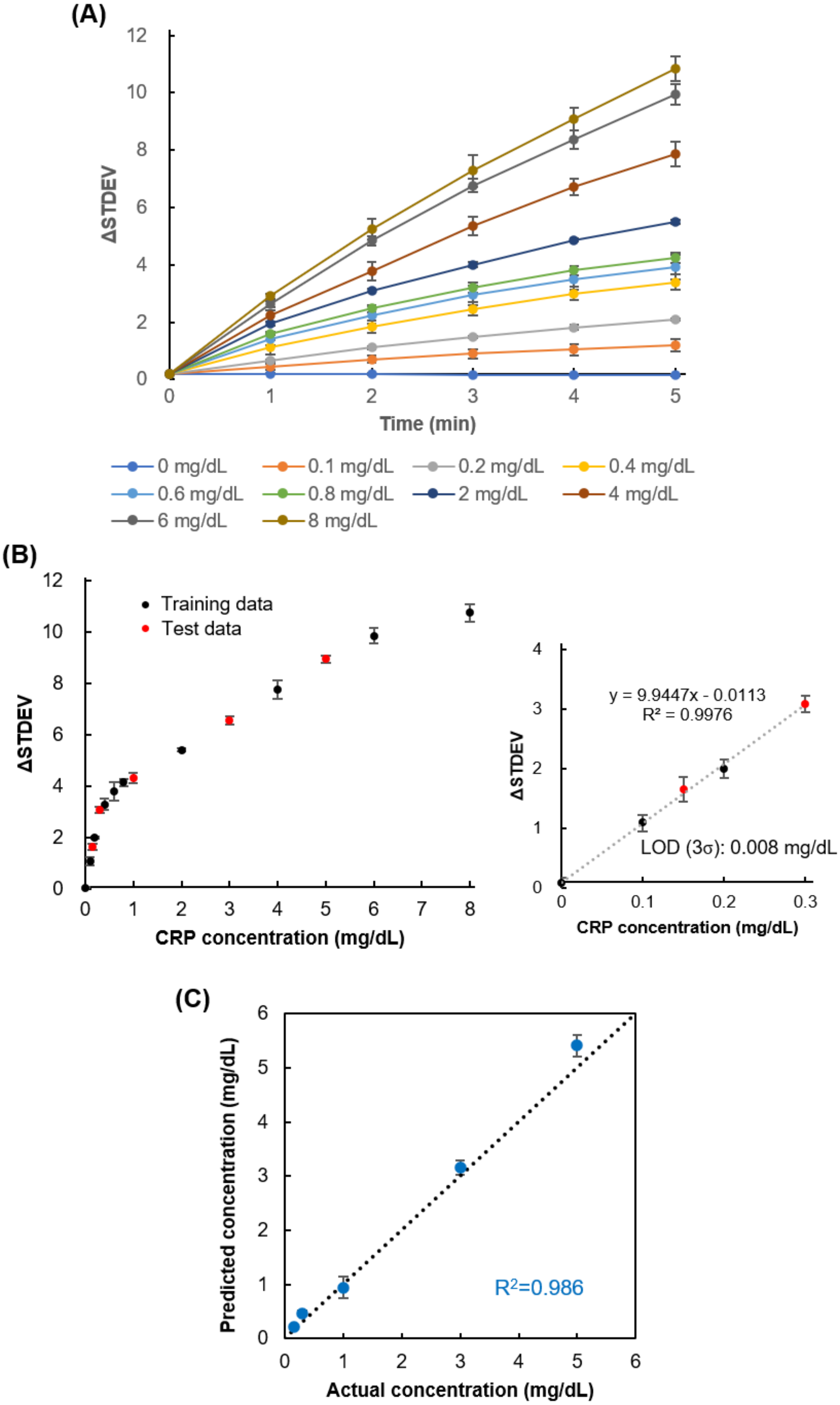

(A)
ΔSTDEV
12
10
8
6
4
2
0
0 1 2 3 4 5
Time (min)
0 mg/dL
0.1 mg/dL
0.2 mg/dL
0.4 mg/dL
0.6 mg/dL
0.8 mg/dL
2 mg/dL
4 mg/dL
6 mg/dL
8 mg/dL
(B)
ΔSTDEV
12
10
8
6
4
2
0
0 1 2 3 4 5 6 7 8
CRP concentration (mg/dL)
Training data
Test data
ΔSTDEV
4
3
2
1
0
0 0.1 0.2 0.3
CRP concentration (mg/dL)
$y = 9.9447x - 0.0113$
$R^2 = 0.9976$
LOD (3σ): 0.008 mg/dL
(C)
Predicted concentration (mg/dL)
6
5
4
3
2
1
0
0 1 2 3 4 5 6
Actual concentration (mg/dL)
$R^2=0.986$

**Figure S9.** Standard deviation of the histogram of intensity and pixel count obtained from the analysis of images for each CRP concentration sample. Mixture of latex reagents from Nanopia® CRP and I-Gear Pro CRP (S) (5/3, v/v) was used in this measurement. (A) Time course of the standard deviation extracted from images taken at 1-minute intervals for each CRP concentration sample. (B) Plots of CRP concentration versus change in standard deviation (ΔSTDEV) at 5 min. The right panel is the standard curve at below 0.3 mg/dL to estimate a limit of detection (LOD), which was calculated as the CRP concentration corresponding to the ΔSTDEV value derived by adding three times the standard deviation to the mean of the blank measurements. (C) Plots of correlation between true CRP concentration and AI-predicted CRP concentration by machine learning using feature data sets (Model 2). The dotted line shows the theoretical value.
